# Actin-dependent peripheral localization of Myosin Id in immature neurons

**DOI:** 10.64898/2026.12.12.773587

**Authors:** Kenyu Nakamura, Kentaro Itagaki, Sae Sanaka, Yui Kurama, Tetsuya Sasaki

## Abstract

Myosin Id accumulates in the actin-rich spines of hippocampal neurons. We asked whether it also concentrates at the tips of growing neurites early in development and whether this localization depends on filamentous actin (F-actin). We expressed EGFP–Myosin Id in primary mouse hippocampal neurons and examined its distribution by confocal microscopy at 5 days in vitro (DIV5). In vehicle-treated neurons, EGFP fluorescence was prominent at neurite tips and along phalloidin-positive regions of the cell periphery. After 30 min of exposure to latrunculin A, phalloidin labeling was sparse. EGFP fluorescence remained visible along neurites, but the enrichment at their tips was no longer apparent. In both conditions, perinuclear fluorescence overlapped with staining for calnexin, an endoplasmic reticulum marker. These qualitative observations suggest that an intact actin cytoskeleton helps maintain the peripheral enrichment of EGFP–Myosin Id in immature neurons.

## Introduction

As a neurite extends, actin filaments assemble into bundles in growth cone filopodia and into a branched network in lamellipodia. Turnover of these filaments allows the leading edge to change shape and direction (Dent et al., 2011). These actin-rich protrusions provide sites where myosins can link filaments to the plasma membrane.

Myosin Id is a short-tailed class I myosin. The motor domain of class I myosins interacts with actin, while the tail homology 1 (TH1) domain can bind membrane phospholipids (McIntosh and Ostap, 2016). In the adult rat cortex, Bähler et al. (1994) detected Myosin Id, then called myr 4, in the somata and apical dendrites of a subset of pyramidal neurons. In the developing mouse brain, Myosin Id is enriched in the hippocampal formation at postnatal day 7 (Benesh et al., 2012).

Koshida et al. (2018) found that deleting the TH1 domain reduced Myosin Id enrichment in dendritic spines of hippocampal neurons at 14 days in vitro (DIV14). To determine whether Myosin Id also accumulates at actin-rich sites earlier in development, we examined mouse hippocampal neurons at DIV5. We compared the distribution of EGFP–Myosin Id with phalloidin labeling of filamentous actin (F-actin) in vehicle- and latrunculin A–treated neurons. We also used calnexin staining to examine the distribution of EGFP–Myosin Id around the nucleus.

## Results

In the vehicle-treated neuron in Figure 1A, EGFP–Myosin Id fluorescence extended from the soma along the neurites. Several tips appeared brighter than the adjacent shafts. At these tips, the merged image showed overlap between the EGFP and phalloidin signals. The enlargement of the soma showed a similar pattern along short protrusions at the cell margin.

**Figure 1.**
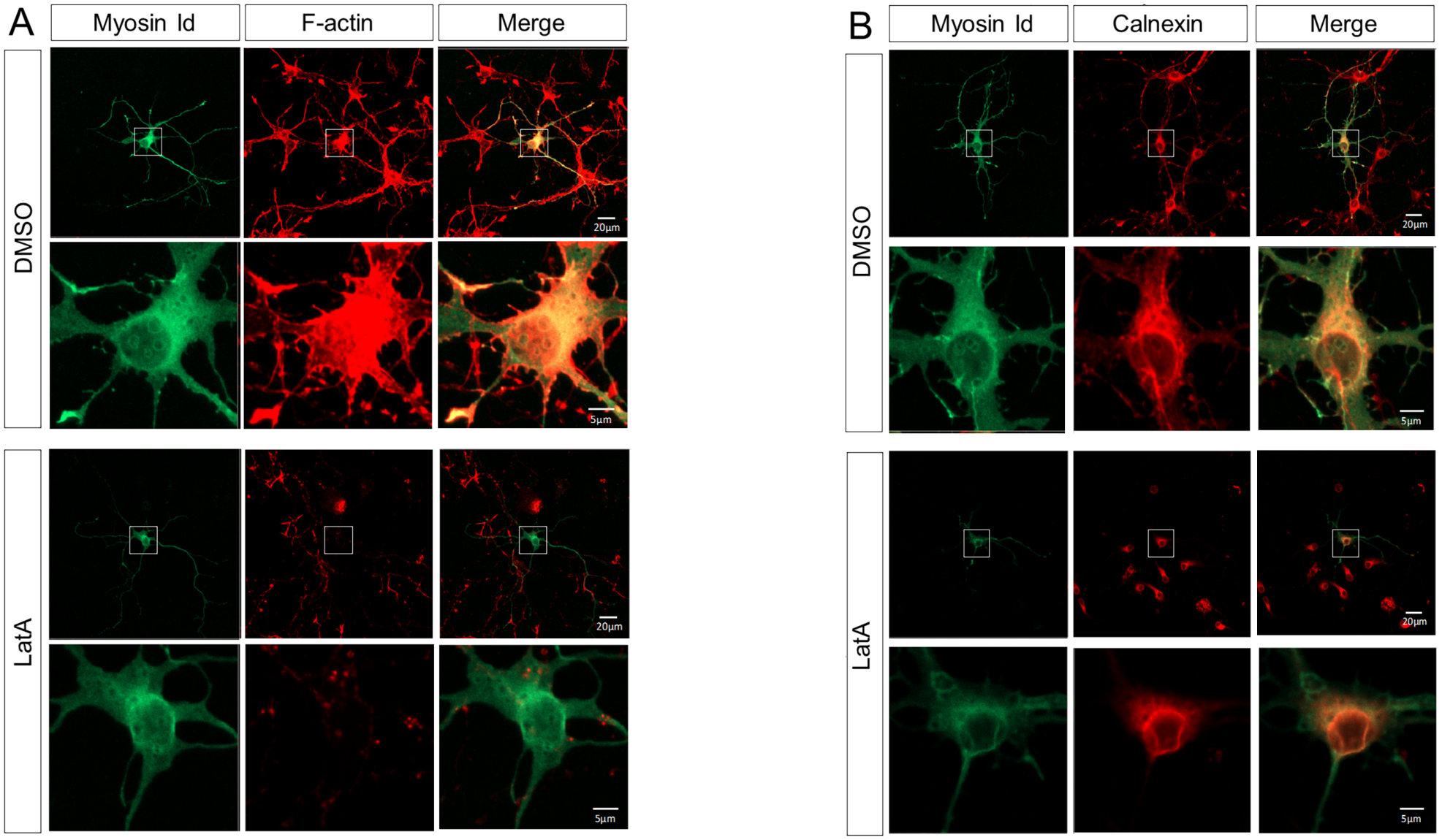
EGFP–Myosin Id localization in hippocampal neurons at DIV5. Each panel shows a vehicle-treated neuron (DMSO, upper two rows) and a neuron exposed to 5 μM latrunculin A for 30 min (LatA, lower two rows). The left column shows direct EGFP–Myosin Id fluorescence (green), the middle column shows the indicated marker (red), and the right column shows the merged images. The boxed regions are enlarged below each overview. Scale bars, 20 μm (overviews) and 5 μm (enlargements). **(A)** Phalloidin labels F-actin. The focal enrichment of EGFP–Myosin Id at neurite tips and along the somatic margin in the vehicle control is less apparent after LatA treatment. **(B)** Calnexin immunofluorescence. The enlargements show the overlap of the two signals around the nucleus under both conditions.

After latrunculin A treatment, the phalloidin signal was much weaker, with scattered puncta visible in the enlarged field (Figure 1A). EGFP fluorescence remained visible in the soma and extended along the shafts into the distal portions of the neurites. The tips showed little contrast with the adjacent shafts.

We next examined the somatic fluorescence in a separate set of neurons labeled for calnexin, a marker of the endoplasmic reticulum (ER). In the vehicle control, the two signals overlapped around the nucleus and in the adjacent cytoplasm (Figure 1B). In the latrunculin A–treated neuron, the two signals formed a band of overlap along the nuclear perimeter.

## Discussion

At DIV5, the most conspicuous difference between treatments was the distribution of fluorescence within individual neurites. EGFP–Myosin Id was detectable along the shafts under both conditions, whereas enrichment at the tips was apparent only in the vehicle control. This pattern suggests that F-actin helps concentrate the fusion protein at the distal end of a neurite. A fixed image cannot distinguish between reduced delivery to the tip and shorter retention there.

The localization of Myosin Id in dendritic spines at DIV14 depends in part on its TH1 domain (Koshida et al., 2018). At a neurite tip, the proximity of F-actin to the plasma membrane could allow the motor and TH1 domains to engage actin filaments and membrane lipids simultaneously (McIntosh and Ostap, 2016). Such interactions could help retain Myosin Id at the cell margin. Testing this model would require comparing the localization of the intact protein and a TH1 deletion mutant at DIV5.

The perinuclear signal was already present in the vehicle control. Its presence after latrunculin A treatment alone cannot establish that Myosin Id moved from the tips to the soma. Lund et al. (2005) detected Myosin Id on the axolemma and smooth ER of degenerating rat axons after F-actin degradation. This finding raises the possibility that membrane interactions help retain Myosin Id in some compartments after actin disruption. In the somata examined here, the overlap with calnexin cannot distinguish binding to the ER membrane from the presence of the fusion protein in adjacent cytoplasm.

The shape of a neurite tip also affects the amount of fluorescent protein in the optical section. A change in tip geometry could therefore contribute to the difference between treatments. Comparing tip-to-shaft fluorescence ratios for EGFP–Myosin Id and a soluble volume marker in the same cell would help separate these effects. The images shown here do not establish how frequently this pattern occurs across cells or cultures. Quantifying the distribution of endogenous Myosin Id in independent cultures would test how well the fusion protein reflects its native localization. Our qualitative observations suggest that the peripheral enrichment of EGFP–Myosin Id is more sensitive to actin disruption than its perinuclear localization.

## Materials and methods

All animal experiments were conducted in accordance with the University of Tsukuba’s guidelines for the care and use of laboratory animals.

### Primary neuronal culture and transfection

We prepared primary hippocampal neurons from C57BL/6J mouse embryos at embryonic day 16.5 (E16.5) using the dissociation procedure described by Koshida et al. (2018). We maintained the neurons on coated coverslips at 37 °C in a humidified atmosphere with 5% CO_2_.

We expressed Myosin Id with an N-terminal EGFP tag using the pEGFP-C1 construct described by Koshida et al. (2018). We transfected neurons with Lipofectamine 2000 (Invitrogen) and imaged EGFP fluorescence directly. No anti-Myosin Id antibody was used.

### Actin depolymerization

At DIV5, we treated cultures for 30 min at 37 °C with 5 μM latrunculin A (Wako, 125-04363), an inhibitor of actin polymerization (Coué et al., 1987). Control cultures received the same volume of dimethyl sulfoxide (DMSO). Fixation followed immediately after treatment.

### Fluorescence labeling and imaging

We fixed neurons in 4% paraformaldehyde in phosphate-buffered saline (PBS) and permeabilized them with Triton X-100. For F-actin labeling (Figure 1A), we incubated the cells with fluorescently labeled phalloidin (Molecular Probes) for 30 min at room temperature. For calnexin labeling (Figure 1B), we blocked the cells with normal goat serum and incubated them with rabbit anti-calnexin antibody (Abcam, 1:1,000). After washing with PBS containing 0.05% Tween-20, we applied Alexa Fluor 568–conjugated goat anti-rabbit IgG (H+L) (Abcam, 1:500). We mounted coverslips in PermaFluor (Thermo Scientific).

We acquired images with a Zeiss LSM 510 confocal microscope and a 40× water-immersion objective (NA 1.2) using identical settings for both treatments. We compared the distribution of EGFP–Myosin Id qualitatively.

## Acknowledgements

We thank Kyoko Kishi for valuable discussions and for critically reading the manuscript. We used ChatGPT (OpenAI) to assist with drafting and revising the manuscript and checking references.

## Author contributions

K.N. and K.I. curated the data and wrote the original draft. S.S. and Y.K. curated the data and reviewed and edited the manuscript. T.S. conceived the study, acquired funding, wrote the original draft, and reviewed and edited the manuscript.

